# Hydrogen sulfide couples environmental temperature and metabolism across animals

**DOI:** 10.64898/2026.11.28.769902

**Authors:** Brighid A. Cantwell, Ariana A. Coley, Oreoluwa D. Erinfolami, Babak Behnam, John R. Bracht

**Affiliations:** Biology Department, American University, Washington DC 20016

## Abstract

The mechanisms by which ectothermic organisms couple environmental temperature to oxidative phosphorylation remain poorly understood. Here, we identify hydrogen sulfide (H_2_S), a gasotransmitter with broad roles in cellular signaling and physiology, as a regulator of temperature-dependent metabolism in the Devil Worm, *Halicephalobus mephisto*. A thermal shift of just 1.5 °C produced a marked reprogramming of mitochondrial metabolism accompanied by altered expression of the H_2_S-biosynthetic enzyme cystathionine β-synthase (CBS). Manipulating H_2_S independently of temperature recapitulated the temperature-dependent metabolic phenotype, including changes in spare respiratory capacity, supporting a direct role for H_2_S in coupling temperature to mitochondrial function. We further examined this relationship using transcriptomic datasets spanning diverse animal taxa and found temperature-dependent regulation of H_2_S biosynthetic machinery across both protostome and deuterostome lineages, as well as in human cells exposed to different thermal regimes. Together, these findings identify H_2_S signaling as an evolutionarily conserved mechanism linking environmental temperature to mitochondrial metabolism.

## Introduction

More than 99% of extant animal species are ectothermic, with whole-body endothermy restricted primarily to birds and mammals (*1*). However, our understanding of ectotherms’ acclimatization to moderate thermal fluctuations remains limited (*2*) because mechanistic studies of thermal adaptation have focused primarily on responses to acute heat stress, with emphasis on induction of heat shock proteins and cytoprotective pathways (*3*). Indeed, despite decades of work on thermal physiology in ectotherms, the molecular mechanisms by which small, ecologically realistic changes in environmental temperature reprogram organismal metabolism remain largely unknown (*4, 5*).

Here we investigate how modest, ecologically relevant temperature differences reprogram metabolism in the absence of overt thermal stress. We identified the gasotransmitter hydrogen sulfide (H_2_S), as a key mediator of a metabolic state shift across a gradient of less than 2°C. We further identify its enzymatic source, cystathionine β-synthase (CBS), as a driver of metabolic state change in the Devil Worm, *Halicephalobus mephisto (6)*. Finally, we show that transcript levels of CBS and two other H_2_S biosynthetic enzymes respond to moderate thermal gradients across animal phylogeny including the zebrafish (an ectothermic vertebrate) and in isolated human cells in culture, suggesting the role of the gasotransmitter in coupling metabolism and temperature may be widely conserved. This is a new function for this key metabolic pathway, which has previously been linked primarily to lifespan and aging across diverse animal phyla (*7*–*9*) and adaptive responses to stress, including ER stress and SARS-CoV-2 infection (*10*–*12*). Our findings reposition H_2_S as a central player in moderate thermal acclimatization, rather than acute stress response. Understanding how H_2_S influences metabolism as a result of temperature shifts may shed light on how ectotherms maintain energy homeostasis during anthropogenic climate change.

## Results

Our previous work showed that basal respiration ramps with temperature but that spare capacity displayed an unexpected non-linear response between 20 °C and 25 °C (*13*). Here we narrow the thermal window of this response. To perform these experiments, we synchronized and cultured *H. mephisto* at their optimal growth temperature of 37 °C for two days, allowing them to reach adulthood. We then shifted the animals to the evaluation temperature for 24 h and ran Seahorse mitochondrial stress-tests as previously reported (*13*) (Figure 1A). The differential temperatures induce an unavoidable variation in animal staging. For many biological processes, reaction rates increase approximately twofold for each 10 °C rise in temperature (Q_10_ ≈ 2), consistent with Arrhenius temperature dependence over a limited physiological range (*14*).

**Figure 1.**
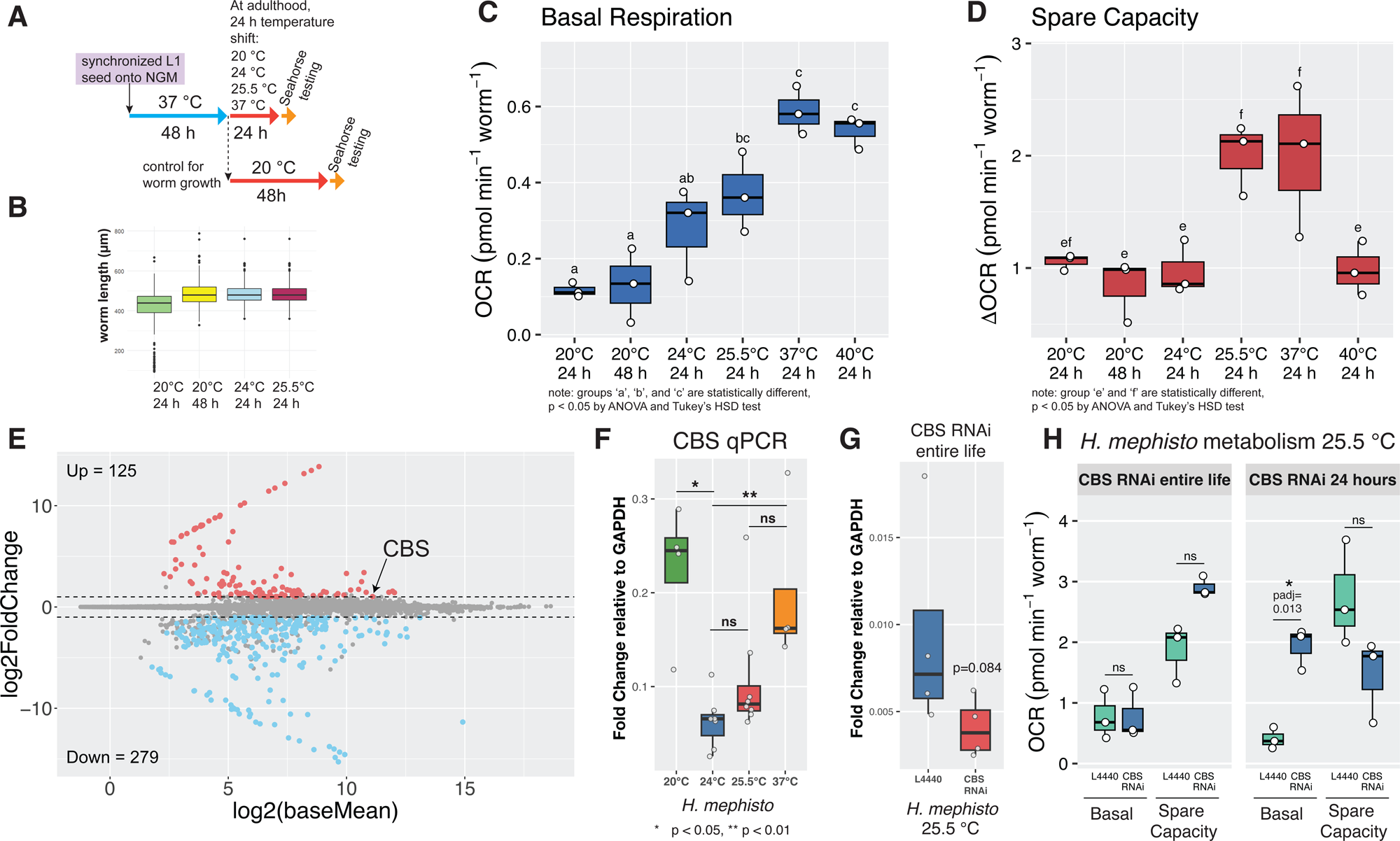
Identification of a thermally discontinuous metabolic shift and CBS as a thermally responsive gene in *H. mephisto*. (**A**) schematic of nematode culture methods used to obtain synchronized *H. mephisto* adults for testing at different temperatures. (**B**) measurement of worm lengths to confirm maturity and synchronicity. (**C**) Seahorse assay of basal respiration. (**D**) Seahorse assay of spare capacity. (**E**) Differential gene expression analysis of the 24°C vs 25.5°C animals, with increase showing genes induced at 25.5°C relative to 24°C. (**F**) Quantitative PCR of CBS expression normalized to GAPDH in *H. mephisto* at 20 °C, 24 °C, 25.5 °C, and 37 °C. Points represent biological replicates. Boxes indicate median and interquartile range. Statistical comparisons were performed on ΔCq values of CBS relative to GAPDH.Statistical significance by Kruskall-Wallace followed by Dunn’s post-hoc test. *, p<0.05, **, p<0.001. (**G**) Feeding RNAi interference (RNAi) of CBS decreases its abundance relative to L4440 control, in *H. mephisto*. Quantitative PCR of CBS expression, normalized to GAPDH, is shown. Worms were grown to adulthood at 37 °C and then shifted to 25.5 °C for 24 hr prior to harvest. P=0.084 by Student’s 2-tailed t-test. (**H**) Seahorse measurement of basal respiration and spare capacity after RNAi of CBS. RNAi was performed two ways, either whole-life (as described for panel G) or for the last 24 hours when adult worms were shifted to 25.5 °C prior to Seahorse. Statistical significance was assessed using two-sided, unpaired Welch’s t-tests with Holm correction across the two respiratory endpoints within each experiment (n = 3 replicate wells per treatment; * padj < 0.05; ns, not significant). Abbreviations: OCR, Oxygen Consumption Rate. Spare capacity = maximal respiration (OCR) -basal respiration (OCR).

Assuming that this relation also governs worm development, we evaluated a 48 h 20 °C control, which captures later stages of development. Importantly, this 48 h control is predicted to sample developmental stages beyond those reached in 24 h either at 24 °C or 25.5 °C (Figure 1A). Worm length measurements showed that by 24 h, the populations had reached a stable adult length (Figure 1B)(*6*). Metabolic analysis confirmed that a basal respiration correlates with thermal environment, not developmental stage. Basal respiration increases with temperature (Figure 1C). Basal oxygen consumption in both 20 °C samples were statistically not different from each other and lower than the 24 °C, 25.5 °C, 37 °C and 40°C animals. Confirming our earlier results, the spare capacity breaks into two statistical groups: animals exposed to 20 °C through 24 °C show lower spare capacity (Δ OCR of ∼1 pmol * min^-1^ worm^-1^), while that of 25.5 °C and 37 °C was higher (Δ OCR of ∼2 pmol * min^-1^ worm^-1^) (Figure 1D). As expected, animals held at 40 °C show stable basal respiration (Figure 1C) but reduced spare capacity (Figure 1D) as expected with thermal mitochondrial decoupling. These results suggest that very small temperature shifts can move the animals between two fundamentally different metabolic states.

To examine the molecular basis of the metabolic shift we performed transcriptomic analysis of the animals exposed to 24 °C vs 25.5 °C. Consistent with the altered metabolic states of the animals, differential expression identified n= 404 total differentially regulated transcripts, n=125 upregulated (2-fold) and n=279 downregulated (2-fold) (Figure 1E). When evaluating the upregulated genes at 25.5 °C we were particularly intrigued by Cystathionine β-Synthase (CBS), which is the fourth-highest in basal expression among the upregulated genes (Figure 1E). CBS is a key player in the transsulfuration pathway, which converts the amino acid methionine to cysteine, and generates endogenous hydrogen sulfide in the process (*15, 16*). Increasingly recognized as a gasotransmitter, endogenously generated hydrogen sulfide is a metabolic effector (*7*–*10*), raising the possibility that CBS may be a driver of the metabolic shift observed here. Quantitative PCR of *H. mephisto* cultured at different temperatures reveals a distinctively U-shaped plot with maximal expression at 20 °C and 37 °C and a statistically significant dip in the middle (Figure 1F). Consistent with the RNA-seq results, the 25.5 °C versus 24 °C measurements revealed an approximately 1.5-fold increase in CBS level that does not reach statistical significance (Dunn’s test, p = 0.15).

To directly test the role of CBS in metabolic reprogramming we constructed a feeding RNAi plasmid for *H. mephisto* by cloning a portion of the cDNA into the L4440 vector consistent with established *Caenorhabditis elegans* methodology (*17*). We performed feeding RNAi in two ways: for the entire life of the animals (from plating as synchronized L1s at 37 °C to their shift as adults to 25.5 °C for 24 hours) or, just for the last 24 hours at 25.5 °C. To test for RNAi knockdown we used the whole-life RNAi animals and observed an approximately twofold reduction in CBS mRNA relative to controls, although this difference did not reach statistical significance in a two-tailed test (Figure 1G; two-tailed Student’s t-test of ΔCq values, *P* = 0.084).

Metabolic analysis of these CBS RNAi animals uncovered unexpected dynamism. First, the whole-life RNAi produced a slight increase in spare capacity that nevertheless did not reach statistical significance. The 24-hour RNAi test resulted in a strong effect on basal respiration, increasing it approximately 4.7-fold (Holm adjusted p-value 0.013), and spare capacity was statistically unaffected (Figure 1H). These results show that CBS is a key modulator of metabolism in *H. mephisto* and that its effects are surprisingly dynamic. These results also suggest a feedback mechanism might be acting to maintain or increase H_2_S levels after CBS perturbation. This is supported by a literature documenting several feedback mechanisms regulating hydrogen sulfide biosynthesis enzymes (*18*–*20*). In particular, cystathionine-γ-lyase (CSE) is post-translationally inhibited by persulfidation (modification of the -SH group into -SSH) when H_2_S levels are high, providing a direct and rapid negative feedback loop with CBS (*19*). Therefore we chose to pharmacologically inhibit H_2_S levels with aminooxyacetic acid (AOAA), which inhibits CBS and CSE together (*21*) and would be expected to bypass this apparent feedback loop.

The use of AOAA required optimization of its concentration as it has not yet been tested in any nematode species (13, 14). We therefore performed an initial concentration test at 37°C for 72hrs, exposing the animals to three concentrations of AOAA (0.1 μM, 1 μM, and 10 μM) and assessing H_2_S levels by 7-azido-4-methylcoumarin (AzMC) fluorescence imaging of live nematodes (*8*). All three concentrations of AOAA resulted in significantly lowered mean AzMC fluorescence compared to the NGM control *H. mephisto* (p < 0.001) (Figure 2A, 2B). For metabolic analysis we utilized the 1 μM concentration of AOAA as it produced a substantial reduction in AzMC fluorescence without a growth defect apparent in animals exposed to 10 μM. We observed a statistically significant decrease in H_2_S at both 25.5 °C and 37 °C (Figure 2C) that correlated with lowered respiration at both temperatures, but did not reach statistical p < 0.05 significance (adjusted p-values 0.095 and 0.058, Figure 2D, 2E). Together, these data show that manipulating H_2_S alone can metabolically mimic the effects of a lower (24 °C) temperature.

**Figure 2.**
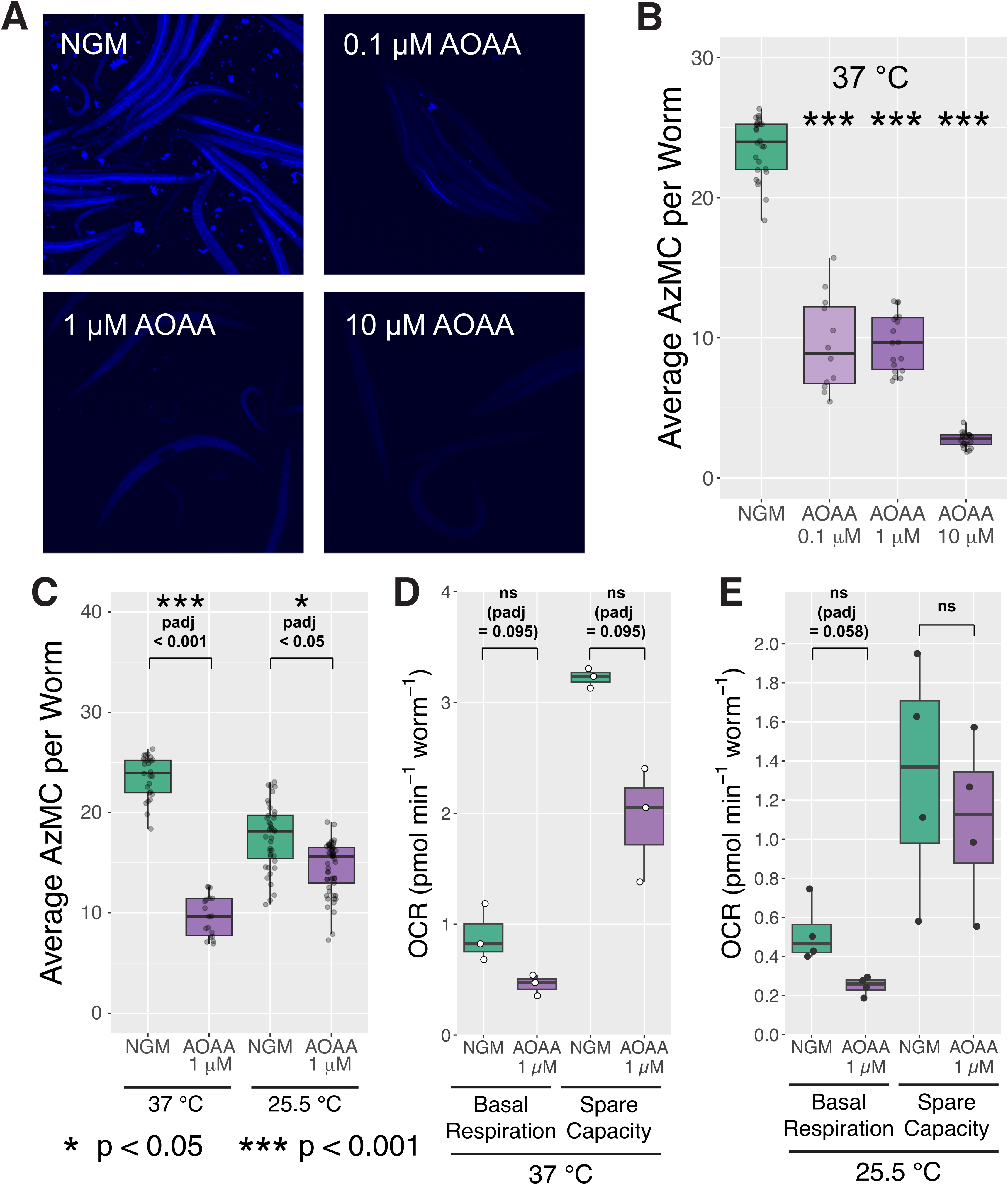
AOAA treatment reduces H_2_S levels and mitochondrial respiration in *Halicephalobus mephisto*. (**A**) Representative confocal images of H_2_S, detected using the fluorescent probe AzMC, in adult *H. mephisto* cultured on NGM or AOAA-supplemented media (0.1 µM, 1 µM, and 10 µM) at 37°C. (**B**) ImageJ quantification of average AzMC fluorescence per worm, showing a dose-dependent reduction in H_2_S levels at both 37°C and 25.5°C . At both temperatures AOAA treatment animals were significantly different from the NGM control (Kruskal–Wallis test followed by Dunn’s post-hoc test, *P* < 0.001.). (**C**) Quantification of average AzMC fluorescence per worm following treatment with 1 µM AOAA at 37°C and 25.5°C. AOAA significantly reduced AzMC fluorescence at both temperatures (adjusted *P* < 0.001 and adjusted *P* < 0.05, respectively. Animals measured by Image J: 37 °C NGM, n= 26 animals, 37 °C AOAA, n=19 animals, 25.5 °C, n=40 animals, 25.5 °C AOAA, n=53 animals). (**D, E**) Seahorse metabolic analysis of basal respiration and spare respiratory capacity in *H. mephisto* cultured on NGM or 1 µM AOAA-supplemented media at (**D**) 37°C or (**E**) 25.5°C. At 37°C, open circles represent individual replicate wells from a single experiment (n = 3 wells per treatment); statistical comparisons were performed using two-sided Welch’s t-tests with Holm correction. At 25.5°C, filled circles represent the means of three replicate wells from each of four independent experiments (n = 4 experiments per treatment); statistical comparisons were performed using two-sided paired t-tests with Holm correction. AOAA reduced both basal respiration and spare respiratory capacity at both temperatures, although neither reduction reached statistical significance after multiple-testing correction. OCR, oxygen consumption rate; ns, not significant; *P*adj, adjusted *P*-value; * *P* < 0.05; *** *P* < 0.001.

We also tested the effect of increasing H_2_S in 24 °C animals, utilizing the H_2_S-emitting compound FW1256 (9). Consistent with the model, *H. mephisto* exposed to 500 μM FW1256 displayed a statistically higher H_2_S (Figures 3A, 3B, 3C) and elevated spare capacity (Figure, 3D). Together, these findings directly implicate H_2_S in metabolic reprogramming of *H. mephisto* and show that thermally-linked metabolic effects can be mimicked by adjusting the gas while keeping temperature constant.

**Figure 3.**
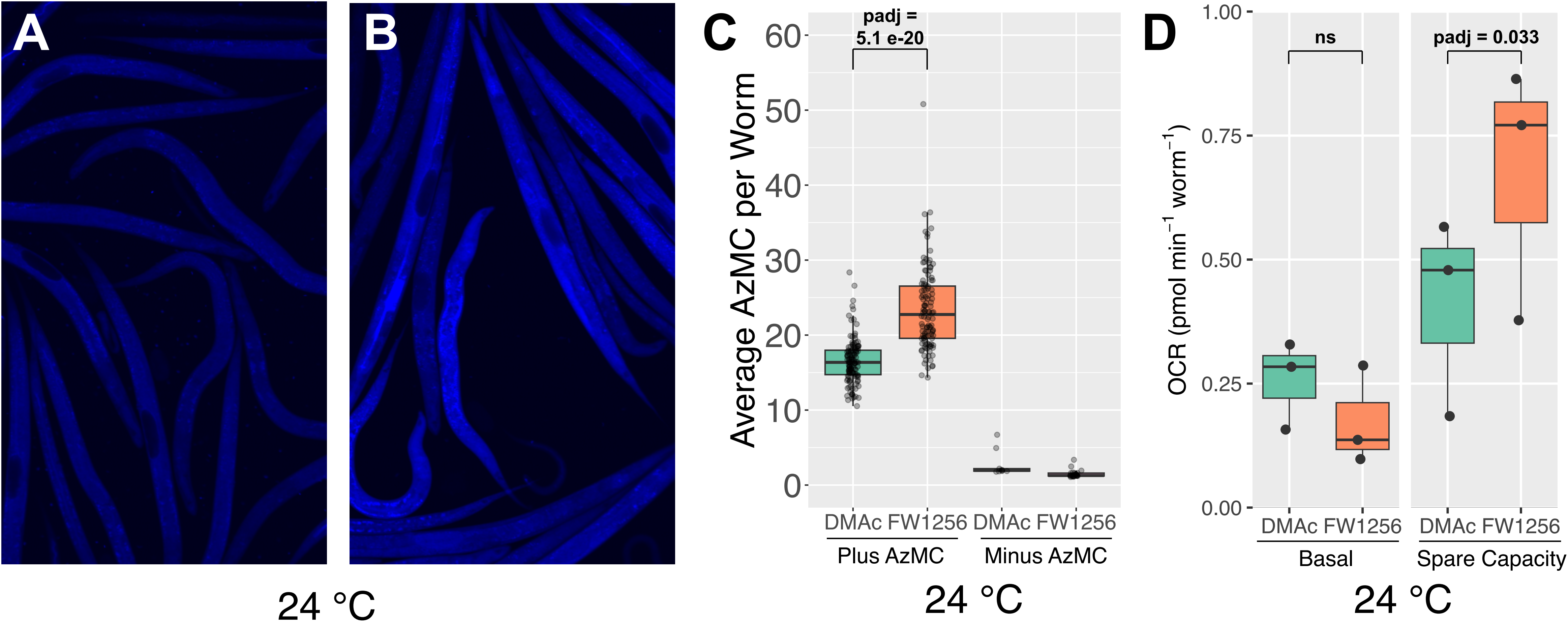
Effects of the slow-release H_2_S donor FW1256 on H_2_S-sensitive fluorescence and respiration in *Halicephalobus mephisto* at 24 °C. **(A, B)** Representative confocal images of AzMC fluorescence in adult *H. mephisto* grown on plates containing the DMAc vehicle control **(A)** or FW1256 **(B). (C)** Mean fluorescence per worm in the presence or absence of the H_2_S-sensitive probe AzMC. Among worms incubated with AzMC, fluorescence was higher in the FW1256 group (n=115 animals) than in the DMAc group (n=127 animals, Dunn’s post hoc test, adjusted *P* = 5.1 x10^-20^). **(D)** Basal oxygen consumption rate and spare respiratory capacity measured by Seahorse respirometry in worms grown on DMAc or FW1256 plates at 24 °C. Each point is the mean of three wells per treatment within one independent experiment (*n* = 3 experiments). For each endpoint, DMAc and FW1256 were compared using a two-sided paired *t*-test, with Holm adjustment across the two endpoints (spare respiratory capacity, adjusted *P* = 0.033).

In *H. mephisto* H_2_S biogenesis is thermally driven by CBS (Figure 1E & 1F). In *C. elegans*, CBS has been reported to play a key role in thermal control of thermally-linked somatic aging (*22*). We therefore performed RT-qPCR on *C. elegans* cultured at 15 °C, 20 °C, and 25 °C, showing that expression was elevated statistically at 25 °C above the other two temperatures: 4-fold over 15 °C and 3-fold over 20 °C (Figure 4A). This dramatic thermal effect on CBS expression inspired us to ask whether temperature might regulate H_2_S production beyond nematodes.

**Figure 4.**
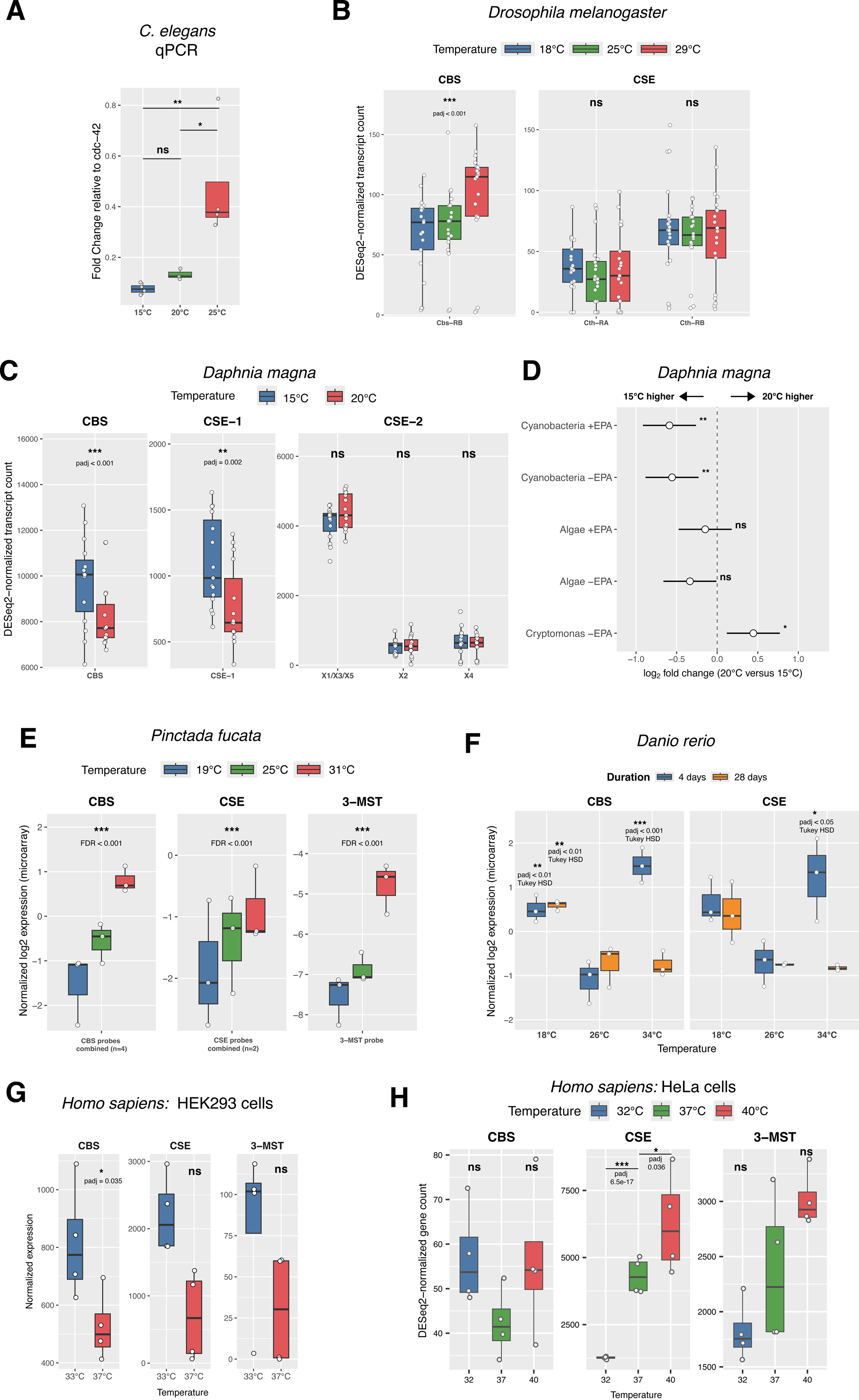
Temperature-dependent regulation of hydrogen sulfide biosynthetic genes across animal taxa. (**A**) Quantitative PCR of CBS expression normalized to cdc-42 in *C. elegans* (Nematoda) at 15 °C, 20 °C, and 25°C. Statistical significance was determined by ANOVA followed by Tukey’s honestly significant difference (HSD) test based on ΔCq values. (**B**) Transcript-level expression of CBS and CSE in *Drosophila melanogaster* (fruit fly; Arthropoda) at 18°C, 25°C, and 29°C, reanalyzed from RNA-seq dataset GSE124136. DESeq2-normalized transcript counts are shown for the indicated isoforms. (**C**) Expression of CBS, CSE-1, and CSE-2 transcripts in *Daphnia magna* (water flea; Arthropoda) at 15°C and 20°C, reanalyzed from RNA-seq dataset GSE130674. DESeq2-normalized counts are shown; CSE-2 transcript models that could not be distinguished reliably by sequence were combined. (**D**) Diet-specific effects of temperature on *D. magna* CBS expression. Points indicate DESeq2-estimated model coefficients, expressed as log_2_ fold changes for 20°C versus 15°C, and horizontal lines denote Wald 95% confidence intervals. Positive values indicate higher expression at 20°C, whereas negative values indicate higher expression at 15°C. (**E**) Expression of CBS, CSE, and 3-MST in *Pinctada fucata* (pearl oyster; Mollusca) at 19°C, 25°C, and 31°C, reanalyzed from microarray dataset GSE57171. Values are normalized log_2_ expression measurements, with probes combined for each gene. (**F**) Expression of CBS and CSE in *Danio rerio* (zebrafish; Vertebrata) following acclimation to 18°C, 26°C, or 34°C for 4 or 28 days. (3-MST probes were not printed on this microarray and thus are not shown). Values are standardized log_2_ microarray expression measurements analyzed by ANOVA followed by Tukey’s HSD test. Plotted p-values contrast the marked box with matching-duration 26 °C controls (i.e., 4-day 18 °C vs 4-day 26 °C samples). (**G**) HEK293 cell expression of CBS, CSE, and 3-MST, cultured at 33 °C and 37 °C (data from this study). (**H**) HeLa cell expression of CBS, CSE, and 3-MST, cultured at 32 °C, 37 °C, and 40 °C, reanalyzed from dataset GSE262498. In all panels, boxes indicate the median and interquartile range, whiskers extend to 1.5 times the interquartile range, and individual points represent biological replicates. Statistical significance for RNA-seq data was determined using DESeq2, with P values adjusted by the Benjamini–Hochberg procedure; microarray data were analyzed using linear models with multiple-testing correction as indicated. CBS, cystathionine β-synthase; CSE, cystathionine γ-lyase; 3-MST, 3-mercaptopyruvate sulfurtransferase.

The production of H_2_S is catalyzed by three widely recognized enzymes: Cystathionine β-Synthase (CBS), cystathionine-γ-lyase (CSE) and 3-Mercaptopyruvate sulfurtransferase (3-MST) (*21*). We reasoned that any of the three could generate H_2_S and we included all three enzymes in our analyses, with the exception of arthropods which are reportedly lacking 3-MST(*23*). We were able to obtain microarray or RNA-seq data from seven additional ectotherms spanning both protostome and deuterostome lineages and two human cell lines, which along with the *H. mephisto* and *C. elegans* data covers ten separate animal species.

### Drosophila melanogaster

Arthropods lack 3-MST (*23*) so we examined CBS and CSE transcript expression in *Drosophila melanogaster* RNA-seq data from a circadian transcriptomics study in which flies were maintained for at least three days at 18°C, 25°C, or 29°C (*24*). Since CBS protein directly regulates and is regulated by the core clock protein CRY1 (*25*), we explicitly tested whether CBS or CSE transcript abundances varied with Zeitgeber time (ZT), and observed no evidence of circadian regulation. We therefore pooled across ZT and compared the thermal conditions with each other. While *Cbs-RB* transcript abundance did not differ between 18°C and 25°C, it increased at higher temperatures by approximately 1.30-fold (18°C vs. 29°C, adjusted *P* = 3.3 × 10^−3^) and 1.35-fold (25°C vs. 29°C, adjusted *P* = 7.4 × 10^−4^) (Figure 4B). In contrast, no thermal alteration to CSE transcripts, *Cth-RA* or *Cth-RB*, was detected (Figure 4B). These results indicate that CBS transcription exhibits a threshold-like induction at elevated temperature rather than a gradual increase across the tested thermal range, consistent with our model that CBS may mediate metabolic state shifts, rather than simply tracking environmental temperatures.

### Daphnia magna

We next analyzed a published RNA-seq dataset from *Daphnia magna* acclimatized to 15°C or, the standard culture temperature of 20°C (*26*). The original study investigated interactions between temperature and dietary long-chain fatty acids using nutritionally deficient diets of the green alga *Acutodesmus obliquus* or the cyanobacterium *Synechococcus elongatus*, each with or without eicosapentaenoic acid (EPA) supplementation. Inspection of the sequencing data additionally revealed a fifth experimental condition—growth on the nutritionally complete alga *Cryptomonas (27)* without EPA supplementation—that was not described in the original publication. Each diet-temperature combination was represented by three biological replicates. To illustrate overall temperature-associated expression patterns, we plotted DESeq2-normalized transcript counts across curated sulfur-gene transcript isoforms. CSE is duplicated in the *D. magna* genome into CSE-1 and CSE-2. Averaged across diets, warming from 15°C to 20 °C was associated with statistically reduced expression of CBS and CSE-1, whereas CSE-2 transcript abundance remained largely unchanged (Fig. 4C). This overall pattern masked a remarkable CBS response to diet: under four dietary conditions CBS expression declined with warming, but growth on *Cryptomonas* completely reversed the direction of regulation, resulting in increased CBS expression at 20°C (Fig. 4D). Together, these data suggest that the regulation of CBS by temperature is a deeply conserved feature and can be reprogrammed by diet.

### Pinctada fucata

To determine whether thermal regulation of CBS, CSE, or 3-MST extends beyond ecdysozoa, we analyzed a published microarray dataset (GSE57171) from the pearl oyster *Pinctada fucata*, a protostome lophotrochozoan (*28*). In this study oysters were acclimated for 72 h to 19°C, 25°C, or 31°C, thermally recapitulating seasonal fluctuations in the South China Sea (19°C in winter to 30°C in summer) (*28*), rather than thermal shock. Consistent with the model, the abundance of all three H_2_S biosynthetic genes increased statistically and progressively with temperature (Figure 4E).

### Danio rerio

We reanalyzed microarray data from a study of long (28-day) and short term (4-day) acclimatization of zebrafish to either lower (18 °C) or higher (34 °C) temperatures relative to the baseline of 26 °C (*29*). In the published study, short term acute responses could be clearly distinguished from long-term thermal adaptation giving way to homeostatic stabilization(*29*). Remarkably, our data captured this dynamic for the two hydrogen-sulfide biosynthetic genes evaluated: they both were statistically induced by 34 °C at 4 days, but this acute thermal activation was lost at 28 days (Figure 4F). However, the low-temperature (18 °C) exposure led to enduring elevation of CBS; CSE did not reach statistical significance but its transcript abundances were increased relative to 26 °C controls (Figure 4F). These data highlight the potential involvement of H_2_S in both acute and long-term acclimatization to different temperatures and extend our findings beyond protostomes to a vertebrate animal.

### Homo sapiens

We analyzed human embryonic kidney (HEK293, cultured in our laboratory) and Henrietta Lacks (HeLa, from SRA accession SRP497938) cells cultured at different temperatures. HEK293 showed a higher expression of CBS at 33 °C than 37 °C; both CSE and 3-MST did not reach statistical significance (Figure 4G). For HeLa cells we observed a surprising downregulation of CBS expression and a remarkably dynamic CSE modulation with temperature (Figure 4H). For CSE, the expression increase from lower to higher temperatures was significant across all comparisons, with a combined 5-fold increase from 32 °C to 40 °C (an 8-degree thermal gradient). These data suggest that human cells retain a thermal responsiveness in the H_2_S biosynthetic machinery that we find in ectothermic animals.

#### Antarctic species

We reasoned that induction of hydrogen sulfide biosynthesis might be especially important in cold-adapted ectotherms. A recently published thermal acclimatization dataset from the British Antarctic Survey provided an opportunity to test this hypothesis across three evolutionarily distant Antarctic species: the amphipod *Paraceradocus miersi* (Crustacea), the limpet *Nacella concinna* (Mollusca), and the sea urchin *Sterechinus neumayeri* (Echinodermata) (*30*). Remarkably, the experimental perturbation was only a 1°C increase in seawater temperature—from the native 1°C to slightly warmer 2°C. This modest shift lies well within the natural thermal range of these Antarctic ectotherms, is far below their upper thermal limits, and does not elicit a canonical heat-shock response after long-term acclimatization (*30*). In the study, animals were acclimated using four thermal regimes (1 h, 1 day, 3 days, or a 3-month acclimatization at 2°C). We therefore analyzed gene expression from the 3-month 2°C acclimatization samples compared to their 1°C controls. Interestingly, all three species upregulated one or more hydrogen sulfide biosynthetic enzymes following long-term acclimatization to 2°C. In *P. miersi*, a temperature-responsive CBS isoform (i10) increased 12.8-fold, whereas a second isoform (i3) remained constitutively expressed (Figure 5A). In *N. concinna*, CSE increased 1.4-fold at 2°C, while CBS showed a similar but non-significant trend (Figure 5B). In *S. neumayeri*, 3-MST increased 3.4-fold following acclimatization, and while CBS isoforms did increase with higher temperature, the effect was non-significant (Figure 5C). Together, these results demonstrate that long-term thermal acclimatization in three evolutionarily divergent Antarctic taxa is consistently associated with increased expression of hydrogen sulfide biosynthetic genes. Our results also show thermal responsiveness is at least in some cases a property of specific isoforms, while other isoforms appear to be constitutively expressed across thermal regimes.

**Figure 5.**
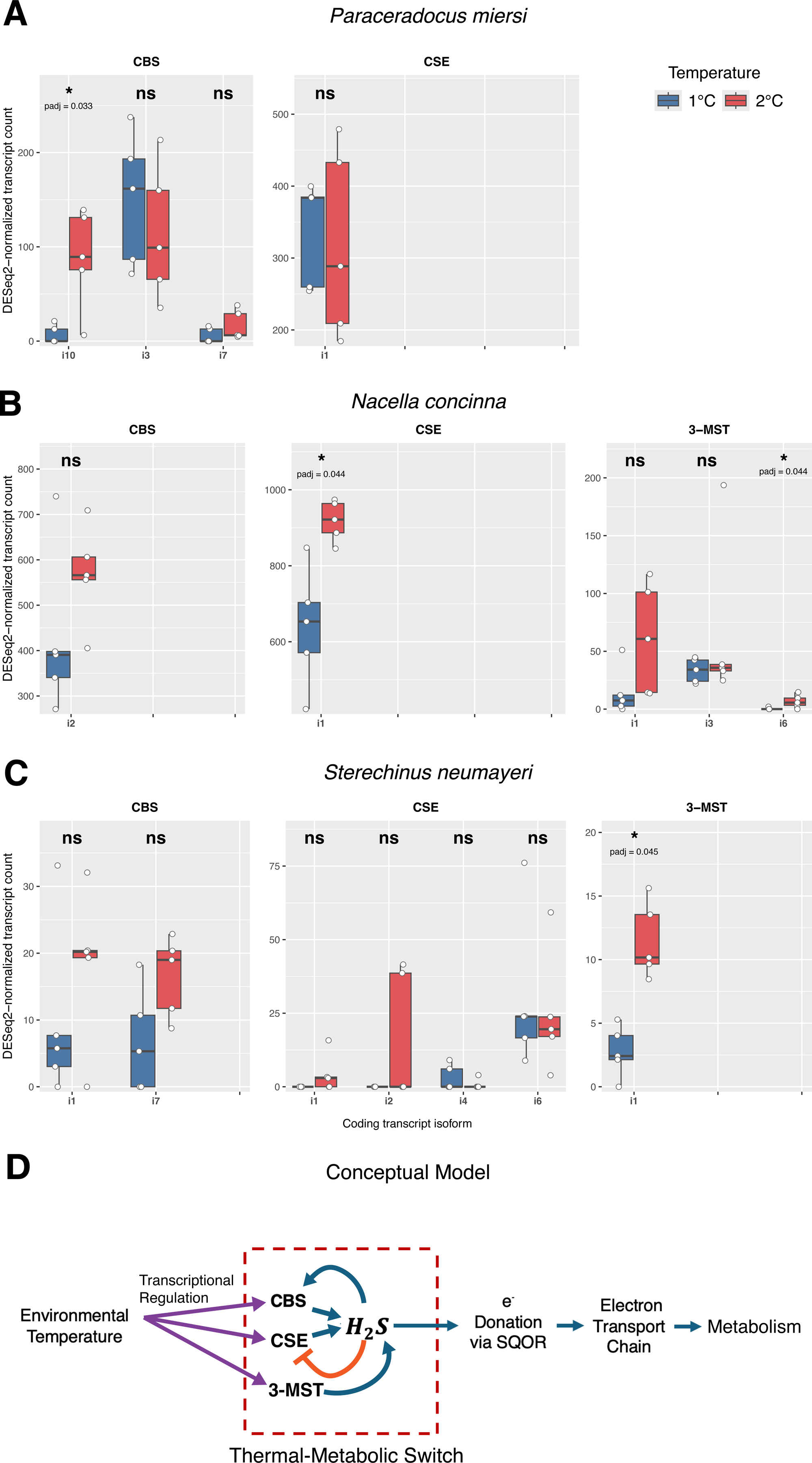
Thermal response of hydrogen sulfide biosynthetic genes in three Antarctic species. (**A**) *Paraceradocus miersi* (crustacean; Arthropoda). (**B**) *Nacella concinna* (limpet; Mollusca). (**C**) *Sterechinus neumayeri* (urchin; Echinodermata). RNA-seq data were downloaded from SRA study PRJEB33967 and statistical significance was determined using DESeq2, with P values adjusted by the Benjamini–Hochberg procedure. CBS, cystathionine β-synthase; CSE, cystathionine γ-lyase; 3-MST, 3-mercaptopyruvate sulfurtransferase. (**D**) Conceptual Model of Thermal-Metabolic Switch mechanism.

## Discussion

In this study we report the dynamic regulation of hydrogen sulfide biosynthetic genes as an organismal response to temperature. We have examined ten species (two nematodes, two mollusks, three arthropods, an echinoderm, and two vertebrates) that are broadly distributed across the animal phylogeny, spanning ecdysozoan protostomes (five species) lophotrochozoan protostomes (two species) and deuterostomes (three species). Of these ten species, eight show statistically significant changes to CBS, one thermally adjusted CSE transcript levels, and one altered 3-MST. Of the two species whose CBS expression was not statistically altered (the limpet *N. concinna* and the urchin *S. neumayeri*) they were both Antarctic, their thermal shift was a single degree Celsius (from 1 °C to 2 °C), and in both cases their CBS transcripts did appear to increase at higher temperatures (though not reaching statistical significance) (Figure 5). Across all ten tested species, a striking level of thermal control of hydrogen sulfide biosynthetic genes was detected across small thermal gradients.

Surprisingly, the direction of regulation varies: in seven ectothermic species the correlation between temperature and H_2_S biosynthetic genes is positive, while in two (*Daphnia magna* and *Danio rerio*) it is negative (with higher transcript abundance at a lower temperature). In *Daphnia magna* the correlation of temperature and CBS expression was completely reversed on a Cryptomonas diet (Figure 4D) suggesting that nutritional requirements can dynamically reprogram the impact of temperature on these genes, which remain nonetheless thermally responsive. Future work is necessary to test whether the observed directional shifts in thermal regulation of hydrogen sulfide biosynthetic genes reflect evolutionary divergence, or whether a nutritional control mechanism is widely conserved.

For most species evaluated metabolic data are not available, but a recent Seahorse metabolic study of zebrafish embryos (*Danio rerio*) showed that a short-term (20 hour) thermal shift from 28 °C to either 18 °C or 33 °C led to increased spare capacity (*31*) consistent with elevated CBS we report at 18 °C and 34 °C in acute (4-day) treatments of adult animals (*29*) (Figure 4E). Future work must be carried out to reconcile embryo and adult-animal data for this organism. Together these data suggest that hydrogen sulfide may be an evolutionarily conserved mechanism of linking environmental temperature with metabolic output even in ectothermic vertebrates.

Here we demonstrate that for *H. mephisto* a small (1.5 °C) thermal differential induces an increase in CBS transcription (Figure 1E) and concomitant metabolic shift (Figure 1D). We demonstrate that increased and decreased H_2_S drives the increase or decrease in oxygen consumption rates of *H. mephisto*, phenocopying thermal effects (Figures 2 and 3). Prior work has linked H_2_S with aging, lifespan, and stress pathways, and here we also show it is central to linking environmental temperature with organismal metabolism. Our work uncovers a thermal control module in which hydrogen sulfide biosynthetic genes are transcriptionally regulated by environmental temperature and, through H_2_S-driven feedback loops both positive (*18, 20*) and negative (*19*), establish the mitochondrial metabolic state (Figure 5D).

Our work has relevance in several different fields. First, our model is relevant to understanding how organisms adapt to anthropogenic climate change, where small thermal shifts–a few degrees Celsius–are modeled (*32*). Thus, understanding how small thermal gradients impact ectothermic metabolism is critical. Second, there are important implications for cancer research. In an immortalized kidney cell line, CBS responds to temperature (Figure 4G) while in the tumor-derived HeLa lineage, CBS has been downregulated and CSE instead is strongly thermally-responsive, increasing five-fold over a gradient of 8 °C (Figure 4H). Importantly, H_2_S has been found to be antiapoptotic and promote development of some cancers (*33*). The thermal difference within the HeLa data (Figure 4H) is well within the range of a single human body, where extremities can be 10 °C cooler than the core temperature (*34*). This suggests that a human being constitutes a number of thermo-metabolic regimes and that temperature should be included as part of the tumor microenvironment. Future work is needed to clarify these important biological questions.

## Acknowledgements

The authors acknowledge Dr. Damien O’Halloran for sharing an incubator, and the anonymous feedback from the reviewers. The authors used ChatGPT (OpenAI) for assistance with language editing and manuscript clarity. All scientific content, analyses, interpretations, and conclusions were reviewed and verified by the authors.

## Funding

The work was supported by NIH (NIGMS) grant 1R15GM146207 to J.R.B.

## Author Contributions

Conceptualization: JRB, BAC

Methodology: JRB

Investigation: JRB, BAC, AAC, ODE, BB

Visualization: JRB, BAC, AAC

Funding acquisition: JRB

Project administration: JRB

Supervision: JRB

Writing – original draft: BAC

Writing – review & editing: BAC, JRB

## Competing Interests

The authors declare no competing interests.

## Data, Code and Materials Availability

All sequencing data are available at GEO accession numbers NNNNNN and NNNNN.

## Notes

### Competing Interest Statement

The authors have declared no competing interest.

## Works Cited

1. L. J. Legendre, D. Davesne, The evolution of mechanisms involved in vertebrate endothermy. Philos. Trans. R. Soc. Lond. B Biol. Sci. 375, 20190136 (2020).

2. L. B. Buckley, J. G. Kingsolver, Evolution of thermal sensitivity in changing and variable climates. Annu. Rev. Ecol. Evol. Syst. 52, 563–586 (2021).

3. M. Horowitz, Heat acclimation, epigenetics, and cytoprotection memory. Compr. Physiol. 4, 199–230 (2014).

4. P. M. Schulte, The effects of temperature on aerobic metabolism: towards a mechanistic understanding of the responses of ectotherms to a changing environment. J. Exp. Biol. 218, 1856–1866 (2015).

5. D. J. Chung, P. M. Schulte, Mitochondria and the thermal limits of ectotherms. J. Exp. Biol. 223 (2020).

6. G. Borgonie, A. Garcia-Moyano, D. Litthauer, W. Bert, A. Bester, E. van Heerden, C. Moller, M. Erasmus, T. C. Onstott, Nematoda from the terrestrial deep subsurface of South Africa. Nature 474, 79–82 (2011).

7. C. Hine, E. Harputlugil, Y. Zhang, C. Ruckenstuhl, B. C. Lee, L. Brace, A. Longchamp, J. H. Treviño-Villarreal, P. Mejia, C. K. Ozaki, R. Wang, V. N. Gladyshev, F. Madeo, W. B. Mair, J. R. Mitchell, Endogenous hydrogen sulfide production is essential for dietary restriction benefits. Cell 160, 132–144 (2015).

8. L. T. Ng, L. F. Ng, R. M. Y. Tang, D. Barardo, B. Halliwell, P. K. Moore, J. Gruber, Lifespan and healthspan benefits of exogenous H2S in C. elegans are independent from effects downstream of eat-2 mutation. NPJ Aging Mech. Dis. 6, 6 (2020).

9. B. Qabazard, L. Li, J. Gruber, M. T. Peh, L. F. Ng, S. D. Kumar, P. Rose, C.-H. Tan, B. W. Dymock, F. Wei, S. C. Swain, B. Halliwell, S. R. Stürzenbaum, P. K. Moore, Hydrogen sulfide is an endogenous regulator of aging in Caenorhabditis elegans. Antioxid. Redox Signal. 20, 2621–2630 (2014).

10. R. Agrawal, V. K. Pal, S. K S, G. J. Menon, I. R. Singh, N. Malhotra, N. C S, K. Ganesh, R. S. Rajmani, A. S. Narain Seshasayee, N. Chandra, M. B. Joshi, A. Singh, Hydrogen sulfide (H2S) coordinates redox balance, carbon metabolism, and mitochondrial bioenergetics to suppress SARS-CoV-2 infection. PLoS Pathog. 21, e1013164 (2025).

11. H. M. Arif, M. Fu, R. Wang, Hydrogen sulfide mitigates iron-induced mitochondrial dysfunction in vascular smooth muscle cells. Biochem. Biophys. Res. Commun. 777, 152279 (2025).

12. T. Panagaki, E. B. Randi, C. Szabo, Role of hydrogen sulfide and 3-mercaptopyruvate sulfurtransferase in the regulation of the endoplasmic reticulum stress response in hepatocytes. Biomolecules 10, 1692 (2020).

13. M. N. Guerin, T. S. Ellis, M. J. Ware, A. Manning, A. A. Coley, A. Amini, A. G. Igboanugo, A. P. Rothrock, G. Chung, K. C. Gunsalus, J. R. Bracht, Evolution of a biological thermocouple by adaptation of cytochrome c oxidase in a subterrestrial metazoan, Halicephalobus mephisto. Commun. Biol. 7, 1214 (2024).

14. A. Krogh, The Respiratory Exchange of Animals and Man (classic Reprint) the Respiratory Exchange of Animals and Man (classic Reprint) (Forgotten Books, London, England, 2022).

15. A. Dawoud, R. A. Youness, K. Elsayed, H. Nafae, H. Allam, H. A. Saad, C. Bourquin, C. Szabo, R. Abdel-Kader, M. Z. Gad, Emerging roles of hydrogen sulfide-metabolizing enzymes in cancer. Redox Rep. 29, 2437338 (2024).

16. K. Zuhra, F. Augsburger, T. Majtan, C. Szabó, Cystathionine-β-synthase: Molecular regulation and pharmacological inhibition. Biomolecules 10 (2020).

17. L. Timmons, Delivery methods for RNA interference in C. elegans. Methods Mol. Biol. 351, 119–125 (2006).

18. S. S. Nandi, P. K. Mishra, H2S and homocysteine control a novel feedback regulation of cystathionine beta synthase and cystathionine gamma lyase in cardiomyocytes. Sci. Rep. 7, 3639 (2017).

19. G. Jia, H. Li, H. Gan, J. Wang, Z. Zhu, Y. Wang, Y. Ye, X. Shang, W. Niu, Persulfidation of human cystathionine γ-lyase inhibits its activity: A negative feedback regulation mechanism for H2S production. Antioxidants (Basel) 13, 1402 (2024).

20. E. B. Randi, G. Casili, S. Jacquemai, C. Szabo, Selenium-binding protein 1 (SELENBP1) supports hydrogen sulfide biosynthesis and adipogenesis. Antioxidants (Basel) 10, 361 (2021).

21. G. Cirino, C. Szabo, A. Papapetropoulos, Physiological roles of hydrogen sulfide in mammalian cells, tissues, and organs. Physiol. Rev. 103, 31–276 (2023).

22. H. J. Lee, A. Noormohammadi, S. Koyuncu, G. Calculli, M. S. Simic, M. Herholz, A. Trifunovic, D. Vilchez, Prostaglandin signals from adult germ stem cells delay somatic aging of Caenorhabditis elegans. Nat. Metab. 1, 790–810 (2019).

23. O. Zatsepina, D. Karpov, L. Chuvakova, A. Rezvykh, S. Funikov, S. Sorokina, A. Zakluta, D. Garbuz, V. Shilova, M. Evgen’ev, Corrigendum to “Genome-wide transcriptional effects of deletions of sulphur metabolism genes in Drosophila melanogaster” [Redox Biol. 36 (2020) 101654]. Redox Biol. 78, 103431 (2024).

24. A. Martin Anduaga, N. Evantal, I. L. Patop, O. Bartok, R. Weiss, S. Kadener, Thermosensitive alternative splicing senses and mediates temperature adaptation in Drosophila. Elife 8, e44642 (2019).

25. S. Cal-Kayitmazbatir, E. Kulkoyluoglu-Cotul, J. Growe, C. P. Selby, S. D. Rhoades, D. Malik, H. Oner, H. Asimgil, L. J. Francey, A. Sancar, W. D. Kruger, J. B. Hogenesch, A. Weljie, R. C. Anafi, I. H. Kavakli, CRY1-CBS binding regulates circadian clock function and metabolism. FEBS J. 288, 614–639 (2021).

26. H. S. Windisch, P. Fink, Transcriptome sequencing of a keystone aquatic herbivore yields insights on the temperature-dependent metabolism of essential lipids, Research Square (2019). 10.21203/rs.2.10031/v1.

27. M. Hiltunen, M. Honkanen, S. Taipale, U. Strandberg, P. Kankaala, Trophic upgrading via the microbial food web may link terrestrial dissolved organic matter to Daphnia. J. Plankton Res. 39, 861–869 (2017).

28. S. Li, C. Liu, J. Huang, Y. Liu, S. Zhang, G. Zheng, L. Xie, R. Zhang, Transcriptome and biomineralization responses of the pearl oyster Pinctada fucata to elevated CO2 and temperature. Sci. Rep. 6, 18943 (2016).

29. L. Vergauwen, D. Benoot, R. Blust, D. Knapen, Long-term warm or cold acclimation elicits a specific transcriptional response and affects energy metabolism in zebrafish. Comp. Biochem. Physiol. A Mol. Integr. Physiol. 157, 149–157 (2010).

30. M. Collins, L. S. Peck, M. S. Clark, Large within, and between, species differences in marine cellular responses: Unpredictability in a changing environment. Sci. Total Environ. 794, 148594 (2021).

31. E. Rollwitz, M. Jastroch, Plate-based respirometry to assess thermal sensitivity of zebrafish embryo bioenergetics in situ. Front. Physiol. 12, 746367 (2021).

32. M. Siegert, A. Atkinson, A. Banwell, M. Brandon, P. Convey, B. Davies, R. Downie, T. Edwards, B. Hubbard, G. Marshall, J. Rogelj, J. Rumble, J. Stroeve, D. Vaughan, The antarctic peninsula under a 1.5°C global warming scenario. Front. Environ. Sci. 7 (2019).

33. W. Gao, Y.-F. Liu, Y.-X. Zhang, Y. Wang, Y.-Q. Jin, H. Yuan, X.-Y. Liang, X.-Y. Ji, Q.-Y. Jiang, D.-D. Wu, The potential role of hydrogen sulfide in cancer cell apoptosis. Cell Death Discov. 10, 114 (2024).

34. C. M. Lee, S.-P. Jin, E. J. Doh, D. H. Lee, J. H. Chung, Regional variation of human skin surface temperature. Ann. Dermatol. 31, 349–352 (2019).

35. M. Porta-de-la-Riva, L. Fontrodona, A. Villanueva, J. Cerón, Basic Caenorhabditis elegans methods: synchronization and observation. J. Vis. Exp., e4019 (2012).

