## Supplemental Methods for "Hydrogen sulfide couples environmental temperature and metabolism across animals"

### Supplementary Materials

#### Materials and Methods

##### Nematode Culturing

Nematodes were cultured as previously described (*13*). Two specific assays were utilized as described below.

###### *H. mephisto* specific egg prep assay

We used a previously published egg prep technique previously described for *C. elegans* for use in *H. mephisto (35)*. Ideally, 2 to 3 standard 60mm OP50-seeded NGM plates with *H. mephisto* are cultured to ensure an optimal number of eggs are collected. The *H. mephisto* plates are washed using M9 buffer and collected into a 15 ml conical centrifuge tube. To harvest, the tube is spun in a swinging bucket centrifuge at 400 rcf for 2 min. For bleach treatment we follow the previously published "recipe 4" (*35*). Pelleted worms and eggs are resuspended in 5 ml of fresh M9, to which is added the 2X bleach solution (2.42 ml $dH_2O$, 1.25 ml 4M NaOH, 1.33 ml Clorox Bleach, 6% sodium hypochlorite) for a total volume of 10 ml. The conical tube is vigorously shaken, with occasional brief vortexing, for around 7 minutes. Immediately the tube is spun down and the supernatant is poured out. A minimum of three washes are carried out by centrifugation (2 min 400g), each time decanting the supernatant and replacing it with fresh M9 to 12-13 ml and with resuspension of the pellet. After the third centrifugation and decanting, the tube is filled to only 5 ml of M9 and antibiotics are added (5 μl Kanamycin, 10 μl Ampicillin). The *H. mephisto* eggs were spun overnight at 37 °C in a rotary mixer to hatch (~40 RPM). After overnight hatching, the synchronized L1 larvae are seeded onto fresh NGM plates, then put at 37 °C, and cultured 48 hours to reach adulthood.

###### Synchronized adult-testing experimental protocol

First, a *H. mephisto* specific egg prep technique was done to isolate the eggs from the worms and eliminate contamination as outlined above. The following day, the hatched, synchronized L1 larvae are seeded onto fresh NGM plates and put at 37 °C and cultured 48 hours to reach adulthood. At this stage the adult worms are washed to new specialized plates or temperature conditions, with appropriate control plates, for testing for 24 hours, followed by either Seahorse or confocal analysis. From egg-prep to data collection, the standard experiment takes 5 days.

##### Differential gene expression analysis by temperature in *H. mephisto*

Synchronized *H. mephisto* were cultured on standard NGM plates at 37 °C for 48 hours and shifted to either 24 °C or 25.5 °C for 24 hours prior to harvest. Quadruplicate biological replicates were harvested using the Zymo Duet DNA/RNA MiniPrep Plus kit (Cat # D7003) and RNA integrity validated by agarose gel electrophoresis prior to sequencing. Sequencing was performed on an Oxford Nanopore GridION using the SQK-PCB114.24 kit following manufacturer's instructions.

Reads were mapped using HISAT2 v2.2.1 onto the *H. mephisto* diploid genome assembly and Stringtie v. 2.2.1 was used to produce a transcript-level count matrix. Differential expression analysis was performed using DESeq2 (1.50.2) in R, contrasting the 24 °C with 25.5

°C. Transcripts with fewer than 10 reads in at all samples were excluded prior to analysis. Shrunken $log_2$ fold changes were calculated using the apeglm shrinkage method for effect-size estimation. For visualization the log2 fold change and baseMean values were used to create a scatterplot in ggplot2 (v3.5).

#### Preparation of *H. mephisto* and *C. elegans* for CBS qPCR

Four temperature conditions were used for *H. mephisto* (20°C, 24°C , 25.5°C, 37°C) and 3 temperature conditions were used for *C. elegans* (15°C, 20°C, 25°C). Each individual temperature condition had n=4 total replicates, for a total of 28 samples across both nematode species. Both nematodes were cultured using our protocol for synchronizing adults. Culturing for all conditions took place on standard NGM plates seeded with OP50 and followed a 72hr culture protocol, with 48 hours at either 37 °C (*H. mephisto*) or 20 °C (*C. elegans*) followed by 24 hours at the experimental temperature. Once the worms spent 24 hours at their experimental temperature, they were harvested for RNA. When harvested, worms were washed and pelleted to 150 μl in M9 and then brought up to 300 μl in DNA/RNA Shield Buffer for storage and frozen at -80°C. Once thawed, RNA extraction was done using the Zymo Duet DNA/RNA MiniPrep Plus kit (Cat # D7003). cDNA synthesis was done using the AzuraFlex cDNA Synthesis Kit (Cat #AZ-1997). QPCR was carried out using AzuraQuant FastGreen Lo Rox (Cat # AZ-2105) and amplification in a Roche LightCycler 96 instrument. Primers used for C. elegans and *H. mephisto* qPCR were designed using Geneious Prime version 2025.0.3 and are listed in Table 1.

#### CBS RNAi

CBS cloning followed protocols previously described for *C. elegans* (*17*). Plasmid pBC002 was constructed by amplification of CBS sequence from cDNA using the primers 'CBS *H. mephisto* KpnI' and 'CBS *H. mephisto* NotI' (Table 1) to generate the insert which was subsequently digested and ligated into L4440 using T4 DNA ligase (ThermoScientific Cat # EL0014).

Feeding RNAi was accomplished using E. coli (HT115) that contained either the control vector (L4440) or pBC002 (*H. mephisto* CBS knockdown plasmid) which were induced by standard methods with IPTG for dsRNA expression (*17*). Culturing for the nematodes follows the timeline for *mephisto* synchronized adult method with temperature shift (i.e., 37 °C for 48 hours and then 25.5 °C for 24 hours) and RNAi was carried out two ways: continuously during the animal's entire life (i.e., the synchronized *H. mephisto* L1 population was plated directly onto the CBS RNAi or L4440 vector control plates for the experiment), or for 24 hours (when the animals shift to 25.5 °C for 24 hours). Seahorse Metabolic analysis was performed as previously described (*13*). Boxplots of both qPCR and Seahorse data were generated in R (4.5.3) with the ggplot2 (v3.5) package.

For CBS RNAi qPCR we used the animals exposed to CBS RNAi their entire life. RNA extraction was performed using Zymo Duet DNA/RNA MiniPrep Plus kit (Cat # D7003) and cDNA synthesis using the AzuraFlex cDNA Synthesis Kit (Cat #AZ-1997) followed by qPCR using AzuraQuant FastGreen Lo Rox (Cat # AZ-2105) and qPCR in a Roche LightCycler 96 instrument.

#### Seahorse Analysis of oxygen consumption rates

The Seahorse XF HS Mini is used to test Oxygen Consumption Rate (OCR), following the previously published *H. mephisto* protocol (*13*). Unless otherwise indicated we used basal measurements from cycles 5-8, maximal respiration from cycles 10-13, and the last three measurements of sodium azide (generally cycles 20-22, but if we ran six azide cycles we used cycles 22-24) consistent with previous work (*13*).

#### Preparation and use of FW1256

As previously reported, FW1256 was used at 500 μM (*8*). FW1256 is hydrophobic so it is dissolved in solvent. Because we found DMSO influences metabolism we used an alternative, N,N-Dimethylacetamide (DMAc). Final concentration of FW1256 is 500 μM in the plate and DMAc is 0.1%, so control plates must have 0.1% DMAc alone. To make FW1256 1000x stock (0.5M), add 40 μl of DMAc to 5 mg of FW1256. To make a 10 ml petri dish first add 10 ml of standard NGM media, then spike in 10 μl of 1000x 0.5M FW1256 stock. Gently swirl the plate to ensure FW1256 is mixed evenly. Fresh OP50 overnight *E. coli* is added to the plate after the media has solidified to provide a food source for nematodes. When storing and using FW1256 plates, it is important to keep them completely separate from other plates being used. It was found that worms on other plates in proximity to FW1256 plates can display artifactually high $H_2S$ skewing results. Optimal results were found by using completely separate incubators for *H. mephisto* in the FW1256 conditions during all incubation periods. When testing FW1256, use 0.1% DMAc plates as controls instead of NGM plates. For the FW1256 experiment we captured maximal respiration at Seahorse cycles 12-15.

#### Preparation and use of $H_2S$ inhibitor drugs

Three initial concentrations were tested for aminooxyacetic acid (AOAA) (0.1 μM, 1 μM, and 10 μM). We created a 0.5M AOAA stock in water and diluted it into the plates at different concentrations. To be used in a 10 ml plate, 2 μl, 20 μl and 200 μl of the stock solution was added to the media as it was poured for each different concentration. Gently swirl the plate to ensure it is mixed evenly. OP50 is added to the plate after the media has dried evenly. Once made, AOAA plates can be used like normal NGM plates. When testing with AOAA, use standard NGM plates as the controls.

#### Preparation for AzMC Imaging

To measure hydrogen sulfide production, we used a fluorescence $H_2S$ sensor probe, 7-azido4-methylcoumarin (AzMC). On the day of imaging, every plate is carefully washed with M9 to avoid contamination and split into two tubes, washed with M9 and concentrated by centrifugation (400 rcf for 2 min) to 100 μl. One of these tubes will receive 1 μl of 5 mM AzMC (dissolved in DMSO), while the other will get 1 μl dimethyl sulfoxide (DMSO) control. Each of these tubes are put back into their temperature condition for 2 hours to incubate, following a previous *C. elegans* protocol (*8*). After 2 hours, each tube is given 1 μl of 100 mM Levamisole to immobilize the worms. The worms are put on slides with 2% agarose-M9 pads and sealed with clear nail polish. Imaging is done on an Olympus FV1200 scanning confocal microscope (Excitation = 405 nm, Emission = 422 nm). Ideally 30-50 individual worms should be imaged per slide, under non-saturating imaging conditions. Once imaged, the photos are quantified using the software ImageJ to extract average fluorescence intensity in each imaged worm. Values obtained from ImageJ are then plotted using R (4.5.3) and RStudio.

#### Computational analysis assistance by AI

Generative AI (ChatGPT vs 5.6 Sol, OpenAI) was used to assist in developing and troubleshooting computational scripts for the retrieval and analysis of publicly available RNA-sequencing datasets from the Gene Expression Omnibus (GEO). This assistance included generating and refining shell and R scripts for sequence-data retrieval, read processing and alignment, gene-level quantification, differential expression analysis using DESeq2, and data visualization. All scripts were reviewed, modified as necessary, and executed by the authors, and all resulting data, statistical analyses, and biological interpretations were independently evaluated and verified by the authors.

#### *Drosophila melanogaster* (RNA-seq)

Public RNA-seq datasets were obtained from GEO accession GSE124136, comprising three independent wild-type experiments performed at 18°C, 25°C, and 29°C. Raw sequencing reads were aligned to the *Drosophila melanogaster* reference genome (Release 6) using HISAT2. Transcript assemblies and gene abundances were generated with StringTie, and gene-level count matrices were produced. Count matrices from the three experiments were merged by gene identifier to generate a single matrix containing 62 samples.

Differential expression analysis was performed in R (4.5.3) with DESeq2 (1.50.2). Genes with fewer than 10 reads in at least three samples were excluded prior to analysis. To account for differences among the independent RNA-seq experiments, gene expression was modeled using the design formula ~ experiment + temperature. Pairwise temperature contrasts (25°C versus 18°C, 29°C versus 18°C, and 29°C versus 25°C) were evaluated using Wald tests with Benjamini-Hochberg correction for multiple testing. $Log_2$ fold changes are reported from the maximum-likelihood estimates, whereas shrunken $log_2$ fold changes were calculated using the apeglm method for effect-size estimation.

The primary dataset comprised 54 RNA-seq libraries collected at three temperatures across six Zeitgeber times (ZT3, ZT7, ZT11, ZT15, ZT18, and ZT23; three biological replicates per condition), supplemented by eight independent validation libraries (62 total).To determine whether Cbs or Cse transcripts exhibited circadian oscillatory behavior, we compared generalized linear models with and without Zeitgeber time using a likelihood ratio test. No evidence of circadian regulation was detected for the Cbs-RB transcript or either of the two CSE transcripts (LRT, $P = 0.57$, 0.93, and 0.74, respectively). We therefore pooled samples across Zeitgeber times and treated them as biological replicates within each temperature for subsequent analyses.

#### *Daphnia magna* (RNA-seq)

Publicly available RNA-seq data from Daphnia magna were obtained from NCBI GEO accession GSE130674 (SRA study SRP109969; BioProject PRJNA391248). The experiment examined animals cultured at 15°C and 20°C under five dietary conditions, with three biological replicates per diet × temperature combination used for RNA sequencing. Dietary treatments consisted of cyanobacteria supplemented with EPA, cyanobacteria without EPA supplementation, green algae supplemented with EPA, green algae without EPA supplementation, and Cryptomonas without EPA supplementation.

Raw sequencing reads were reanalyzed using a HISAT2–StringTie–DESeq2 workflow. Reads were mapped using HISAT2 to the D. magna NCBI RefSeq reference genome assembly GCF_020631705.1 (ASM2063170v1) with the corresponding NCBI genome annotation. Resulting alignments were processed with StringTie using the reference annotation to estimate transcript-level expression and generate transcript-level read-count matrices for downstream differential-expression analysis.

Thus, counts for closely related transcript models were collapsed into biologically interpretable expression features prior to normalization and statistical analysis. CBS expression was represented by the summed counts of four closely related transcript models corresponding to two annotated loci (LOC116930449 and LOC123475910), each represented by two nearly identical transcript models. The first CSE locus (CSE-1; LOC116917273) was represented by the summed counts of two transcript models differing only by a 4-bp indel. The second CSE locus (CSE-2; LOC116917283) contained five annotated transcript models. Three highly similar models (X1, X3, and X5), which could not be reliably distinguished because of near-complete sequence identity, were collapsed into a single X1/X3/X5 expression feature. The structurally distinct X2 and X4 isoforms, which contain substantial unique 5′ or 3′ sequence, were retained as separate expression features. Counts were summed sample-by-sample for each collapsed feature and substituted into the complete transcript-level count matrix prior to normalization. Conservation of total counts before and after transcript collapsing was verified computationally.

Differential-expression analysis was performed in R (4.5.3) using DESeq2 (1.50.2). Features were retained for analysis if they contained at least 10 reads in at least three samples. DESeq2 (1.50.2) normalization and dispersion estimation were performed on the complete transcriptome-wide count matrix, including the collapsed sulfur-metabolism features. The primary factorial model included diet, temperature, and their interaction:

`~ diet + temperature + diet:temperature`

A global temperature-associated likelihood-ratio test (LRT) compared the full diet × temperature model with a reduced diet-only model, testing whether inclusion of temperature and temperature-dependent dietary responses significantly improved model fit. A second LRT specifically evaluated the diet × temperature interaction by comparing the full interaction model with an additive model containing diet and temperature. An additive DESeq2 (1.50.2) model (`~ diet + temperature`) was additionally used to estimate the overall temperature effect while controlling for diet. Diet-specific temperature effects were estimated from the full interaction model.

For the prespecified sulfur-metabolism features, P values were corrected for multiple testing using the Benjamini-Hochberg false-discovery-rate procedure. For diet-specific temperature contrasts, multiple-testing correction was performed separately within each dietary condition. Effect sizes were expressed as log2 fold changes, with positive values for the 20°C versus 15°C contrast indicating increased expression at the higher temperature.

For visualization, DESeq2 (1.50.2) size-factor-normalized counts were extracted and plotted as boxplots, with individual biological replicates shown as jittered points. CBS was represented as a single collapsed expression feature, CSE-1 as a single collapsed feature, and CSE-2 as three expression features corresponding to X1/X3/X5, X2, and X4. Temperature-dependent expression was examined both across all dietary treatments and separately within each diet. For CBS, diet-specific temperature effects were additionally visualized using log2 fold changes for 20°C relative to 15°C with approximate 95% confidence intervals calculated from the DESeq2 (1.50.2) log2-fold-change standard errors.

##### *Pinctada fucata* (microarray)

Publicly available expression data from the mantle of the perl oyster *Pinctada fucata* were downloaded from GEO accession GSE57171. Probe data were extracted from the GPL18625 platform annotation. Because the four CBS probes showed strong concordance (minimum Pearson correlation = 0.823), their normalized $\log_2$ expression values were averaged to generate a single expression value for each biological sample; the two CSE probes were similarly averaged, whereas 3-MST was represented by a single probe. There were three replicates per temperature, 19 °C, 25 °C, and 31 °C, and we examined the pH 8.1 samples only (n=9 total). The deposited expression matrix was already quantile normalized.After confirming high concordance, the CBS and CSE probes were averaged to give gene-level abundance data.Differential expression was assessed using the limma package by fitting a linear model with temperature as the sole experimental factor, followed by empirical Bayes moderation. The resulting P values were adjusted for multiple testing using the Benjamini–Hochberg procedure, and false discovery rates (FDRs) are reported. Boxplots display the distribution of normalized $\log_2$ expression values for each temperature treatment.

##### *Danio rerio* (microarray)

Publicly available zebrafish (*Danio rerio*) liver microarray data were obtained from NCBI GEO accession GSE17756. The experiment examined female liver samples following acclimation to 18°C, 26°C, or 34°C for either 4 or 28 days. Three biological replicates were analyzed for each temperature-duration combination. Raw two-color GenePix microarray files (`.gpr`) were downloaded from GEO, and sample identities and dye assignments were obtained from the corresponding GEO sample metadata.

Raw fluorescence intensities were imported into R (4.5.3) using the limma package with `read.maimages(source = "genepix")`. Background correction was performed using the normexp method with an offset of 50. Within-array normalization was then performed using loess normalization, followed by Aquantile between-array normalization. Because the experiment used a two-color loop design, normalized log-ratio data were modeled using the dye-pair relationships specified for each array. A design matrix representing the individual biological samples was generated using `limma::modelMatrix`, and probe-level expression values were estimated by linear modeling with `lmFit`, followed by empirical-Bayes moderation using `eBayes`.

Probes corresponding to genes involved in hydrogen sulfide biosynthesis were identified by manual inspection of the GPL9074 array annotation. CBS was represented by probe

A_15_P112576, whereas CTH/CSE was represented by two probes, A_15_P471945 and A_15_P114130. No probe corresponding to MPST/3-MST was identified on the array and therefore MPST was not analyzed.

For visualization of probe-level expression, expression values reconstructed from the fitted loop-design model were centered relative to the median expression of the 26°C, 4-day control samples. For genes represented by multiple probes, agreement among probes was assessed using both Pearson and Spearman correlations across biological samples. The two CSE probes were combined only when the minimum Pearson correlation between probes was at least $r = 0.70$. Prior to combining probes, each probe was standardized independently as a z-score so that probes with differing absolute fluorescence-intensity ranges contributed equally. The standardized probe values were then averaged within each biological sample to generate a gene-level CSE expression value. CBS, represented by a single probe, was standardized in the same manner and retained as the corresponding gene-level signal.

Gene-level expression was analyzed using a two-factor linear model containing temperature, acclimation duration, and their temperature × duration interaction. Separate models were fitted for CBS and CSE. Overall factor effects were evaluated by analysis of variance. Pairwise comparisons among all six temperature-duration combinations were calculated from estimated marginal means using the emmeans package with Tukey adjustment for multiple comparisons. Comparisons among temperatures within each acclimation duration were also Tukey-adjusted, whereas comparisons between 4- and 28-day samples within individual temperatures were adjusted using the Holm method.

Expression values were visualized in ggplot2 (v3.5) as boxplots with individual biological replicates overlaid as jittered points. For the final gene-level plots, temperature conditions were displayed as 18°C, 26°C, and 34°C, with 4- and 28-day acclimation durations shown separately. Gene-level values represent standardized microarray expression rather than absolute transcript abundance.

#### HEK293 cells (*Homo sapiens,* RNA-seq long read)

Cells were cultured for two weeks at 33 °C or 37 °C in a 5% $CO_2$ incubator in DMEM media supplemented with 10% FBS and 1X Pen-Strep (Gibco #15070063 ) in quadruplicate wells, passaged at 80-90% confluence until harvest at 90% confluence. The RNA was extracted using the Zymo Duet DNA/RNA MiniPrep Plus kit (Cat # D7003) and the RNA integrity was validated by TAE agarose gel electrophoresis. Sequencing was performed on an Oxford Nanopore GridION using the SQK-PCB114.24 kit following manufacturer's instructions.

Reads were mapped using HISAT2 v2.2.1 onto human genome reference GRCh38. Stringtie v. 2.2.1 was used to generate a gene-level count matrix. Differential expression analysis was performed in R (4.5.3) (DESeq2). The 37°C samples were specified as the reference group, and differential expression was calculated as 33°C versus 37°C. Genes with fewer than 10 reads in at all samples were excluded prior to analysis. The temperature contrasts 37 °C versus 33 °C was evaluated and shrunken $\log_2$ fold changes were calculated using the apeglm shrinkage method for effect-size estimation.

For visualization, DESeq2 (1.50.2) size-factor-normalized gene counts were extracted for CBS, CTH, and MPST. CTH and MPST were displayed as CSE and 3-MST, respectively. Owing to the large number of isoforms (over 40 across the three genes) we analyzed gene-level expression for this study. Statistical annotations on the final figure were based on Benjamini-Hochberg correction across the three prespecified hydrogen sulfide-associated genes.

#### HeLa cells (*Homo sapiens*, RNA-seq)

Publicly available RNA-seq data from HeLa cells cultured at different temperatures were obtained from NCBI GEO accession GSE262498 (SRA study SRP497938). The analysis included four biological replicates at each of three temperatures (32°C, 37°C, and 40°C). Paired-end sequencing reads were retrieved from the Sequence Read Archive and read quality was assessed using FastQC and summarized using MultiQC. Reads were processed with fastp, using automatic paired-end adapter detection (`--detect_adapter_for_pe`).

Processed reads were aligned to the human GRCh38 primary genome assembly using STAR. The genome and gene annotation were obtained from GENCODE release 48. A STAR genome index was generated using the GENCODE v48 GTF annotation and an `sjdbOverhang` of 149. Paired-end reads were aligned using 12 threads, and alignments were output as coordinate-sorted BAM files. BAM files were indexed with SAMtools. STAR gene-count output was also generated during alignment for quality-control purposes.

Gene-level read counts used for downstream analysis were independently generated from the aligned BAM files using featureCounts from the Subread package. Reads overlapping annotated exons were assigned to genes according to the `gene_id` attribute in the GENCODE v48 annotation. Paired-end fragments were counted as read pairs (`-p --countReadPairs`), and libraries were treated as unstranded (`-s 0`).

Expression of genes involved in hydrogen sulfide biosynthesis was extracted from the DESeq2 (1.50.2)-normalized gene-count matrix. These included cystathionine β-synthase (CBS), cystathionine γ-lyase (CTH; CSE), and 3-mercaptopyruvate sulfurtransferase (MPST; 3-MST).Owing to the large number of isoforms (over 40 across the three genes) we analyzed gene-level expression for this study. Ensembl gene identifiers were associated with gene symbols using the GENCODE v48 annotation. For each gene, DESeq2 (1.50.2)-normalized counts were plotted by temperature using ggplot2 (v3.5). Boxplots represented the distribution among four biological replicates at each temperature, with individual biological replicates overlaid as jittered points. Differential-expression statistics, including base mean expression, log2 fold change, standard error, Wald statistic, nominal P value, and Benjamini-Hochberg-adjusted P value, were obtained from DESeq2 (1.50.2) for each temperature comparison.

#### Comparative transcriptomic analysis of Antarctic ectotherms

Public RNA-seq datasets from Antarctic ectotherms were downloaded from the NCBI Sequence Read Archive (SRA) study PRJEB33967 using the SRA Toolkit (`prefetch` and `fasterq-dump`). Adapter sequences and low-quality bases were removed using fastp (v0.24). Quality-filtered reads from each species were assembled de novo with Trinity (v2.15), yielding 118,729, 166,164, and 188,335 transcripts for *P. miersi, N. concinna,* and *S. neumayeri,* respectively. Transcript abundance was quantified by quasi-mapping to the Trinity transcriptome using Salmon (v1.10) with selective alignment (`--validateMappings`), sequence-specific bias correction (`--seqBias`), and GC-bias correction (`--gcBias`). Transcript-level abundance estimates were imported into R (4.5.3) using tximport and analyzed with DESeq2 (1.50.2).

Candidate transcripts encoding cystathionine β-synthase (CBS), cystathionine γ-lyase (CSE/CTH), and mercaptopyruvate sulfurtransferase (3-MST/MPST) were identified by BLAST searches against curated reference protein sequences. Candidate transcripts were manually curated to confirm protein identity, coding sequence completeness, and the presence of conserved catalytic domains. Trinity transcripts belonging to the same locus were grouped using the Trinity `gene_trans_map`, allowing all transcript isoforms associated with each sulfur metabolism gene to be identified. Coding transcript isoforms were designated according to Trinity transcript identifiers (e.g., i1, i2, i3) and analyzed individually; non-coding isoforms were excluded from downstream analyses.

DESeq2 (1.50.2)-normalized transcript counts for each curated sulfur-gene isoform were visualized as boxplots with individual biological replicates overlaid using ggplot2 (v3.5) (v3.5). Statistical significance shown in the figures corresponds to transcript-level differential expression estimated by DESeq2 (1.50.2). For the targeted sulfur-gene analyses, P values were adjusted for multiple testing across the plotted transcript isoforms using the Benjamini–Hochberg false discovery rate procedure. Multi-panel figures were assembled using patchwork and finalized in Adobe Illustrator.

**Table 1. Primers used in the study.**

| Target Gene | Primer | Sequence | Purpose |
| --- | --- | --- | --- |
| *H. mephisto* CBS | Forward (qF4) | CAATCCTAGCAGATCCTTCGATTC | *H. mephisto* qPCR for temperature |
| *H. mephisto* CBS | Reverse (qR4) | TCAACAATATCACGATGAAGTGCAG | *H. mephisto* qPCR for temperature |
| *H. mephisto* GAPDH | Forward | GTCGTCATCTCCGCTCCATC | *H. mephisto* qPCR |
| *H. mephisto* GAPDH | Reverse | GCAGTAACGGCATGAACAGTTG | *H. mephisto* qPCR |
| *C. elegans* CBS | Forward (qF1) | GTGAAGGGCATCAAATTGACCATC | *C. elegans* qPCR |

| | | | |
| --- | --- | --- | --- |
| *C. elegans* CBS | Reverse (qR1) | GTTGAGCAGCCTCATCAGTTTG | *C. elegans* qPCR |
| *C. elegans* CDC42 | Forward | CTGCTGGACAGGAAGATTACG | *C. elegans* qPCR |
| *C. elegans* CDC42 | Reverse | CTCGGACATTCTCGAATGAAG | *C. elegans* qPCR |
| CBS *H. mephisto* KpnI | Forward | agcgccGGTACCGGATCATCTGGAGCAAATATGGTTG | RNAi cloning |
| CBS *H. mephisto* NotI | Reverse | attgatGCGGCCGCCCTTTAGCGACTTGAAGAGCAG | RNAi cloning |
| *H. mephisto* CBS | Forward (qF1) | GAATGTGATGTCTATGCCAAAGCTG | CBS RNAi Knockdown confirmation qPCR (sits outside dsRNA region) |
| *H. mephisto* CBS | Reverse (qR1) | ATACCGGTGTTCCCTGAAGTTG | CBS RNAi Knockdown confirmation qPCR (sits outside dsRNA region) |
